# Cochlear nucleus provides dynamic gain control across sound intensities in central auditory processing

**DOI:** 10.64898/2026.12.29.777411

**Authors:** Shengyin Lin, Guanyu Li, Nicholas Andresen, Hua Zhu, Shuman He, Ruili Xie

**Author notes:** **Corresponding author**: Ruili Xie. These authors contributed equally to this research (Shengyin Lin, Guanyu Li).

## Abstract

Central gain control of auditory activity was widely reported in higher-order nuclei including the inferior colliculus (IC) and auditory cortex (AC). As the first nucleus of the central auditory pathway, the cochlear nucleus (CN) receives all input from the auditory nerve (AN) but has been viewed primarily as a relay, leaving its role in auditory gain control unclear. We addressed this question in CBA/CaJ mice of both sexes under normal hearing and during aging. Auditory brainstem response (ABR) wave I amplitude to clicks increased steadily with sound intensity, reflecting progressively stronger peripheral input, whereas wave II amplitude increased non-monotonically and was strongly suppressed at high intensities, demonstrating dynamic gain control of auditory activity at the CN. The suppression reached 60% at potentially damaging sound levels, underscoring the importance of CN gain control in limiting excitotoxicity and its potential impact on downstream auditory circuits. In contrast, ABR slow wave P_0_, reflecting higher-order responses from the IC and AC, increased progressively without suppression. Wave II/I and P_0_/I ratios revealed that central gain at the CN decreased markedly with increasing sound intensity, mediated at least in part by glycinergic inhibition, whereas gain at the IC/AC remained relatively stable. During aging, both CN and IC/AC gains were enhanced, although the increase was more pronounced at the IC/AC. These findings identify the CN as an important site of central gain control that helps maintain appropriately scaled neural responses along the auditory pathway, thereby supporting hearing across a wide range of sound levels and hearing conditions.

## 1. INTRODUCTION

The auditory system processes sound information across a vast dynamic range exceeding 120 dB, allowing it to amplify and detect the faintest sounds while simultaneously limiting the impact of intense sounds to protect the auditory system from damage. Much of the dynamic range is achieved within the peripheral auditory system through cochlear amplification at low sound levels and nonlinear compression and efferent control at high levels (Avan et al., 2013; Guinan, 2006; Robles and Ruggero, 2001; Yates et al., 1990). In the central auditory system, signal processing involves dynamic gain control of neural activity, enabling the auditory neural networks to encode sound information across a broad range of intensities and auditory contexts, as well as to facilitate adaptation to pathological conditions (Auerbach and Gritton, 2022). This central gain control is well-documented in higher-order auditory structures such as the inferior colliculus (IC) and auditory cortex (AC), especially following peripheral damage, where central responses increase to compensate for reduced sensory input (Auerbach et al., 2014; Chambers et al., 2016a; Chambers et al., 2016b; Harris et al., 2022; Salvi et al., 2016). As the first nucleus of the central auditory system, the cochlear nucleus (CN) receives all sound information from the auditory nerve (AN) and serves as the gateway to the central auditory network (Cant and Benson, 2003). However, it has traditionally been regarded as a relay structure that contributes relatively little to auditory central gain (Auerbach et al., 2014; Chambers et al., 2016a; Clarkson et al., 2016), despite evidence from single-unit recordings of hyperactivity in individual CN neurons following peripheral damage (Brozoski et al., 2002; Cai et al., 2009; Stefanescu et al., 2015; Vogler et al., 2011), as well as evidence of enhanced central compensation within the CN (Schrode et al., 2018). The role of the CN in auditory gain control under both normal and pathological conditions, including aging, remains to be further clarified.

Auditory brainstem response (ABR) is a widely used measure of synchronized neural activity within the auditory system, providing an objective index of auditory function and hearing status (Eggermont, 2019; Hughes, 1985; Webb, 2009). It typically consists of five distinct wave peaks elicited by click or tone stimuli, reflecting neural activity from successive structures and nuclei along the auditory pathway. The neural origins of different ABR waves have been extensively studied across species, with a general consensus that waves I-V primarily reflect neural activity arising from the AN, CN, superior olivary complex (SOC), lateral lemniscus (LL), and IC, respectively (Wang et al., 2025). Following wave V, a slow ABR wave P_0_ with a peak latency of 7-8 ms can also be detected with adequate band-pass filtering, reflecting predominantly late IC activity that temporally overlaps with AC activity (Hughes, 1985; Land et al., 2016; Wang et al., 2025). Auditory central gain was often indexed as the amplitude ratio of ABR central waves to wave I, reflecting amplification or suppression of central auditory responses relative to the peripheral input. Particularly, ABR wave IV/I and V/I ratios were markedly elevated following peripheral damage or aging (Delano et al., 2020; Hickox and Liberman, 2014; Johannesen and Lopez-Poveda, 2021; Lowe and Walton, 2015; Mohrle et al., 2016; Sergeyenko et al., 2013; Suresh and Krishnan, 2021), demonstrating robust central compensation at the LL and IC for reduced sensory input from the periphery. In contrast, although the ABR wave II/I ratio has been reported to increase in a few studies (Clarkson et al., 2016; Lozier et al., 2025; Schrode et al., 2018), it has been much less frequently examined as a central-gain metric, and the role of the CN remains relatively overlooked.

We investigated the roles of the CN in regulating auditory responses across sound intensities under normal hearing and age-related hearing loss (ARHL), and compared its function with that of higher-order auditory nuclei in CBA/CaJ mice. Unlike ABR waves I and P_0_, which increased monotonically with sound intensity, wave II showed a non-monotonic increase and was markedly suppressed at high levels, suggesting that the CN dynamically regulate auditory responses across sound intensity. During aging, central gain increased at both the CN and IC/AC, with a more pronounced enhancement in the IC/AC that maintained steady auditory activity despite a profound reduction in AN input. ABR central waves increased following strychnine treatment, suggesting that auditory central gain was mediated, at least in part, by glycinergic inhibition. Together, these findings identify the CN as an important site of dynamic gain control in central auditory processing, particularly in regulating central auditory activity across sound intensities.

## 2. METHODS

### 2.1. Research animals

CBA/CaJ mice of both sexes were used in three age groups: young (1-6 months), middle-aged (16-22 months) and old (23-29 months). Breeder mice were purchased from the Jackson Laboratory to produce all experimental mice, which were maintained at the animal facility at The Ohio State University until the day of experimental use. All experiments were conducted under the guidance of Institutional Animal Care and Use Committee approved protocol #2018A00000055-R2.

### 2.2. Auditory brainstem response (ABR)

ABRs to clicks were acquired from all mice under anesthesia via IP injection of ketamine (100 mg/kg) and xylazine (10 mg/kg). During the recording, mice were placed on a feedback-controlled heating pad inside a custom-made sound-attenuated box. Body temperature was maintained at 36 *^◦^*C throughout the session. A TZ6-A-P1 system with BioSigRz software from Tucker-Davis Technologies was used for all ABR recordings. Briefly, 0.1 ms monophasic click stimuli with alternating polarity were presented through a free-field MF1 magnetic speaker (Tucker-Davis Technologies), which sit 10 cm away from the left ear of the target mouse. The intensity of the click stimuli varied from 90 dB peak-equivalent sound pressure level (peSPL) to 15 dB peSPL in 5 dB decrement. At each intensity, 512 clicks were delivered at the rate of 21 Hz. ABR signals were recorded from two subdermal electrodes at the ipsilateral pinna and vertex, respectively, and band-pass filtered between 100 Hz and 5 kHz. A third ground electrode was placed at the rump. The recording protocol was repeated once, and the responses from both recordings (1024 responses at each intensity) were averaged to generate the final ABR waveform.

### 2.3. Strychnine treatment

Strychnine treatment was administered to 22 mice (14 young and 8 middle-aged) to suppress glycinergic inhibitory transmission. After the initial ABR recording (control ABR) as described above, these mice were returned to their home cage for 24 hours to fully recover before strychnine treatment. Strychnine stock solution was prepared by dissolving strychnine in ringer’ solution at 2 mg/ml, and stored at 4 *^◦^*C. On the day of the experiment, working solution was made by diluting the strychnine stock solution to 0.4 mg/ml, and administered via IP at the dose of 1.2 μg/g body weight. After a 30-minute waiting period to allow strychnine to take effect, anesthesia was induced through an IP injection of ketamine and xylazine. ABRs to clicks were then recorded (strychnine ABR) using the same protocol as of the control condition. Mice were euthanized immediately upon completion.

### 2.4. Experimental design and statistical analysis

To investigate the dynamic gain control of auditory activity across sound intensities in the CN and the upper nuclei, ABRs were recorded from each mouse in three age groups to compare the peak amplitude, peak amplitude ratios, peak latency, effects of strychnine treatment, and age-related changes among waves I, II, and P_0_. All data measurements were conducted using custom-written algorithms in Igor Pro (Version 6.37; WaveMetrics, Inc.). Statistical analysis was performed using GraphPad Prism (version 6.0h). Student’s t test, Mann-Whitney test, one-way analysis of variance (ANOVA) or Kruskal-Wallis test were used to assess differences within each age group. Two-way repeated measures ANOVA was used to detect sex differences, strychnine effect, or age-related changes, as stated in the Results section. Data were reported as mean ± standard deviation (SD), except in figures where mean ± standard error of the mean (SEM) were plotted for visual clarity.

## 3. RESULTS

### 3.1. Experimental mice

To investigate the central gain control of auditory activity across sound intensities and the age-related changes in the central auditory system, we chose CBA/CaJ mice, which have normal hearing throughout most of their life and develop late onset ARHL (Park et al., 2024; Wang et al., 2021). As shown in Fig. 1, a total of 120 CBA/CaJ mice were used in this study, including 37 females and 33 males in the young group (1-6 months), 21 females and 10 males in the middle-aged group (16-22 months), and 14 females and 5 males in the old group (23-29 months). The average body weight was 23.8 ± 4.6 g (n = 70) in young mice, increased to 37.3 ± 5.1 g (n = 31) in middle-aged mice, and decreased to 31.3 ± 3.4 (n = 19) in old mice (one-way ANOVA: F_(2,117)_ = 98.38, P < 0.0001). Specifically, male mice had significantly larger body weight than female mice at young age (young male: 26.8 ± 4.0 g, n = 33; young female: 21.0 ± 3.1 g, n = 37; unpaired t test: F_(32, 36)_ = 1.694, P < 0.0001), but no sex difference in body weight was detected in middle-aged (mid-male: 39.7 ± 4.3 g, n = 10; mid-female: 36.2 ± 5.1 g, n = 21; unpaired t test: F_(9, 20)_ = 1.401, P = 0.0744) and old groups (old-male: 31.7 ± 2.6 g, n = 5; old-female: 30.8 ± 3.7 g, n = 14; Mann Whitney test: P = 0.6370).

**Figure 1.**
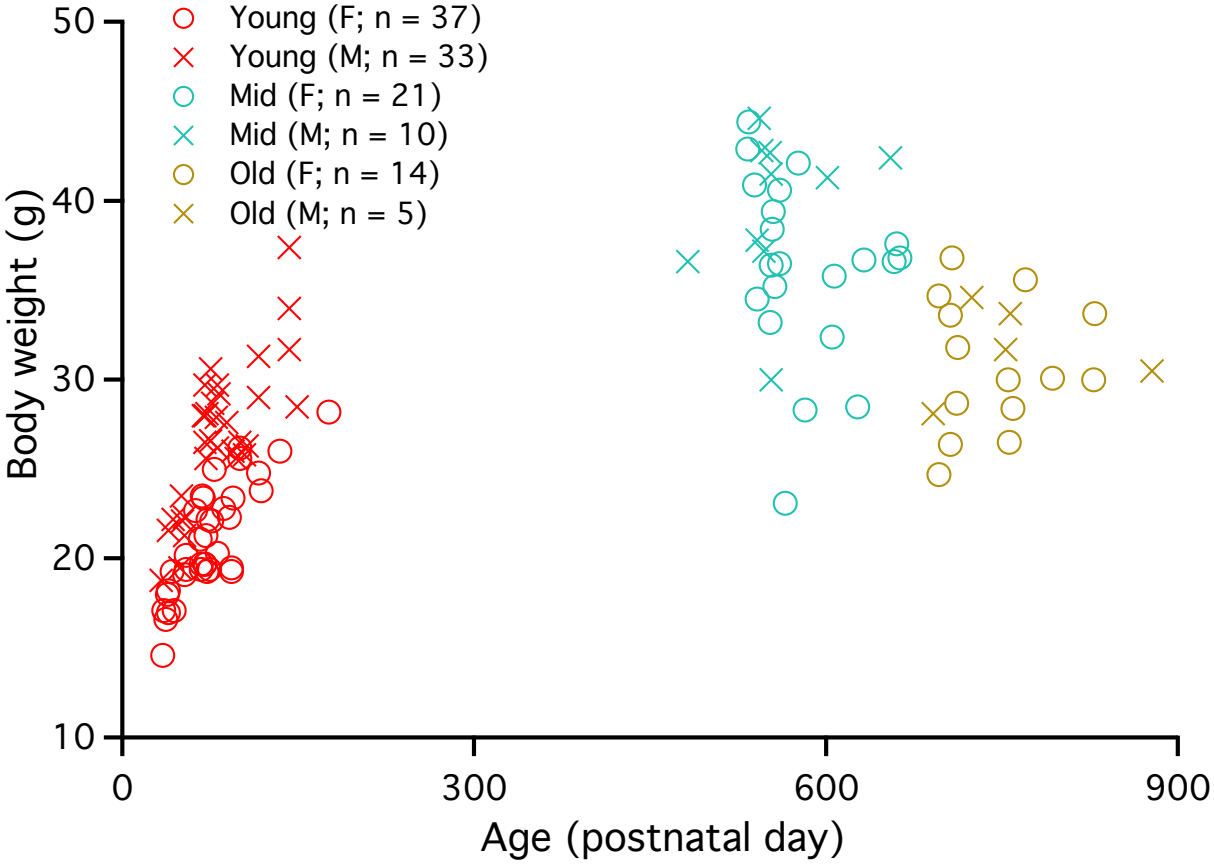
Summary information of CBA/CaJ mice. Colors represent three different age groups. F, female; M, male; n, number of mice.

### 3.2. Auditory activity is dynamically regulated in the CN across sound intensities

To investigate the dynamics of auditory responses across intensities under normal hearing, we tested ABRs to clicks at intensities from 90 to 15 dB peSPL in 5 dB decrement in young CBA/CaJ mice. Responses were wide-band filtered between 100 Hz and 5 kHz to capture not only the traditional five ABR wave peaks, but also a slow positive wave P_0_, representing activities from higher-order nuclei of the inferior colliculus (IC) and auditory cortex (AC) (Land et al., 2016; Wang et al., 2025). As shown in Fig. 2A, clicks at increasing intensities evoked progressively larger ABR waves. Particularly, waves I, II and slow wave P_0_ were clearly identifiable across suprathreshold click intensities. In contrast, waves III, IV, and V were identifiable at intensities below 75-80 dB peSPL but became less distinct at higher sound levels. We therefore analyzed waves I, II, and P_0_ to characterize the dynamics of auditory response across sound intensities at distinct stages of the auditory pathway. Specifically, wave I reflects peripheral input at the AN, wave II reflects auditory activity originating from the CN, and slow wave P_0_ reflects higher-order responses at the IC/AC (Land et al., 2016; Wang et al., 2025).

**Figure 2.**
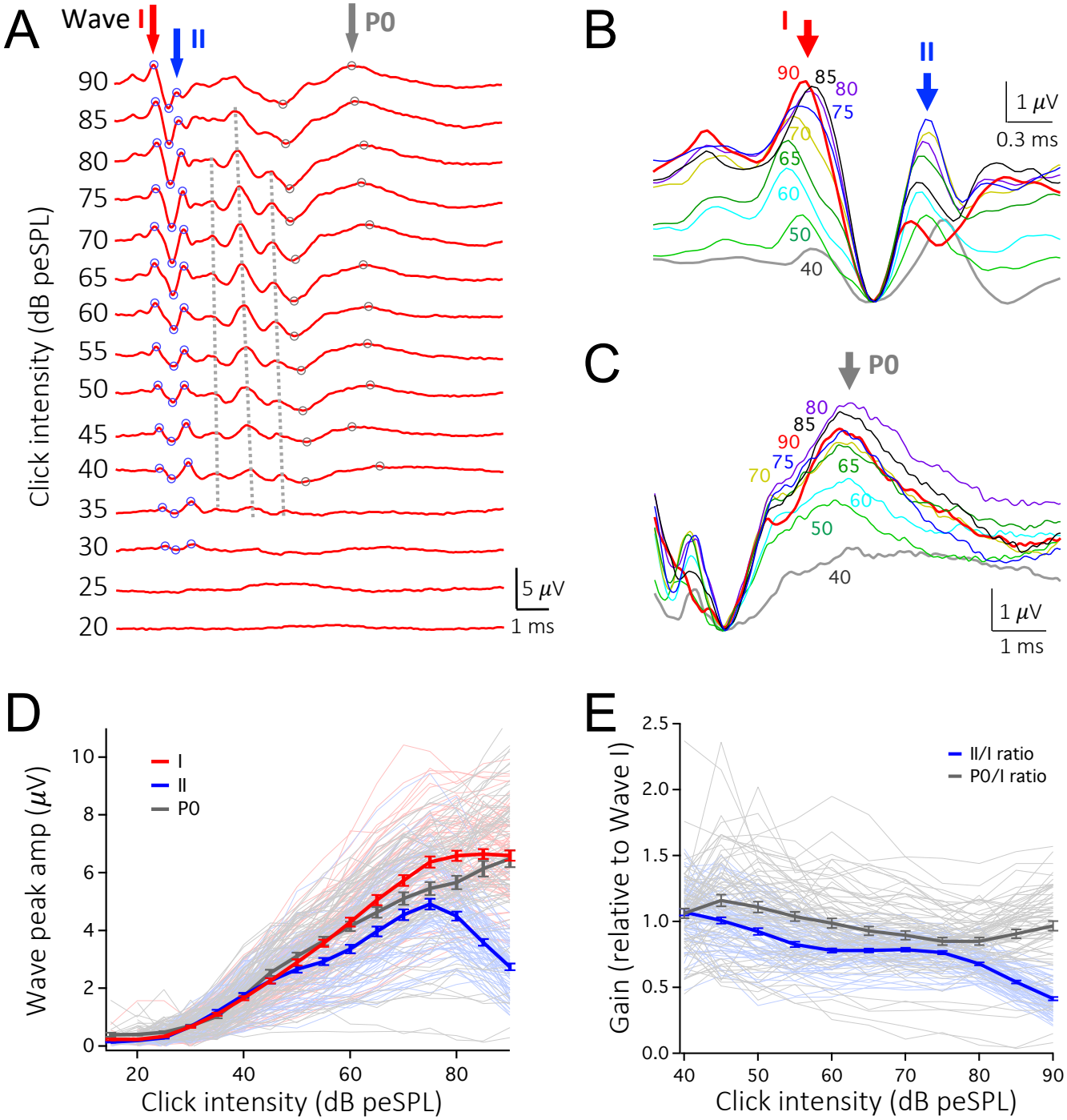
Auditory response is dynamically regulated in the cochlear nucleus across intensity levels. (**A**): Example ABR recording from a young CBA/CaJ mouse in response to clicks. Wave peaks I, II, and P_0_ can be identified across different intensities, as marked by arrows. Circles mark wave peaks and troughs. Dashed lines mark recognizable wave III, IV, and V, respectively. (**B**): Magnified ABR traces from (**A**) aligned at the trough after wave I. Colored numbers label click intensities in dB peSPL. Notice that wave I peak amplitude increased with intensity, whereas wave II amplitude initially increased with intensity and then markedly decreased at above 75 dB peSPL. (**C**): Magnified ABR traces from (**A**) aligned at the trough preceding wave P_0_. Wave P_0_ amplitude generally increased with click intensity. (**D-E**): Summary wave peak amplitudes (**D**) and gains of wave II and P_0_ relative to wave I (**E**) in all mice. Thin lines in **D-E** represent individual mice and thick lines represent mean ± SEM.

We first measured the peak amplitude of the ABR waves to examine their dynamics across intensities. Wave I amplitude was calculated as the voltage difference between wave I peak and the following trough (first and second blue circles in Fig. 2A), and wave II amplitude as the voltage difference between the trough and wave II peak (second and third blue circles). Consistent with previous reports, wave I amplitude increased monotonically with increasing click intensity (Fig. 2B), reflecting progressively stronger peripheral sensory input to the CN, the first nucleus of the central auditory nervous system. Surprisingly, wave II amplitude increased with intensity at low levels up to 75 dB peSPL to reach the maximum, and markedly decreased at higher levels. As shown in Fig. 2B, the wave II amplitude evoked by a 40 dB peSPL click was comparable to that evoked by a 90 dB peSPL click, despite the drastic difference in AN input, as evidenced by the corresponding wave I amplitudes. More specifically, the 40 dB peSPL click evoked a small wave I and a relatively larger wave II, indicating signal amplification in the CN, whereas the 90 dB peSPL click evoked a much larger wave I but a drastically smaller wave II, indicating signal suppression. In contrast, the slow wave P_0_ amplitude increased with click intensity without such drastic reduction at high levels (Fig. 2C). The intensity-dependent amplitudes of all three ABR waves across 70 young mice were summarized in Fig. 2D, demonstrating the monotonic increase of wave I and P_0_ amplitudes, but non-monotonic changes of wave II amplitude with substantial reduction at high intensities.

To compare the dynamics of central auditory responses in the CN and higher-order auditory nuclei (IC/AC), relative to that of the peripheral AN input, we calculated the wave II/I and P_0_/I amplitude ratios as indices of central gain. As shown in Fig. 2E, wave II/I ratio decreased with increasing click intensity from 1.07 (suggesting signal amplification) at 40 dB peSPL to 0.41 (suggesting signal suppression) at 90 dB peSPL. Linear regression showed a reduction slop of -0.011/dB (P < 0.0001), equivalent to an 11% decrease in central gain per 10 dB increase in sound intensity. In comparison, wave P_0_/I ratio remained relatively stable across sound intensities, showing only a modest overall decline with increasing intensity (slop: -0.0050/dB; linear regression: P = 0.0037) but an increase at intensities above 80 dB peSPL. These results indicate that the CN dynamically adjusts its gain to regulate the magnitude of central auditory responses to peripheral AN input across sound intensities, exhibiting increased gain to weak sounds and decreased gain to loud sounds. Notably, auditory responses at the CN were suppressed by ∼60% at potentially damaging intensities (≥ 90 dB peSPL), which likely attenuates subsequent responses throughout the central auditory pathway, thereby reducing the risk of excitotoxicity within central auditory circuits. Consequently, following dynamic gain control in the CN, higher-order auditory nuclei exhibit a relatively flat input-output function (Fig. 2E), maintaining appropriately scaled levels of auditory activity across a broad range of sound intensities. Thus, these results suggest that, as the first neural station of the central auditory pathway, the CN plays an important role in regulating auditory activity across sound intensities, thereby shaping signal processing throughout the central auditory system.

We further compared the ABR measurements between male and female mice within the young group. No significant sex differences were detected in peak amplitudes of wave I, II, and P_0_, as well as the P_0_/I ratio (two-way repeated measures ANOVA: wave I, F_(1,68)_ = 0.5947, P = 0.4433; wave II, F_(1,68)_ = 2.864, P = 0.0952; wave P_0_, F_(1,68)_ = 0.6902, P = 0.4090; P_0_/I ratio, F_(1,68)_ = 0.0485, P = 0.8264). The wave II/I ratio was slightly higher in female mice (two-way repeated measures ANOVA: II/I ratio, F_(1,68)_ = 10.99, P = 0.0015; Sidak’s multiple comparisons test: P < 0.01 at 45, 50, 55 dB peSPL). In middle-aged and old mice, we performed the same analyses and did not observe any significant sex differences in any of the above measurements (two-way repeated measures ANOVA: middle-aged wave I, F_(1,29)_ = 1.520, P = 0.2275; middle-aged wave II, F_(1,29)_ = 0.4372, P = 0.5137; middle-aged wave P_0_, F_(1,29)_ = 1.994, P = 0.1686; middle-aged II/I ratio F_(1,29)_ = 1.241, P = 0.2744; middle-aged P_0_/I ratio, F_(1,29)_ = 0.4051, P = 0.5294; old wave I, F_(1,17)_ = 0.0073, P = 0.9327; old wave II, F_(1,17)_ = 0.0155, P = 0.9024; old wave P_0_, F_(1,17)_ = 1.004, P = 0.3303; old II/I ratio F_(1,17)_ = 1.257, P = 0.2777; old P_0_/I ratio, F_(1,17)_ = 0.7103, P = 0.4111). The overall lack of sex differences in our dataset may be attributable to the broad age ranges within each group and the insufficient sample sizes in middle-aged and old groups that prevent adequate assessment of sex differences. We therefore pooled data from male and female mice within each age group for subsequent data analyses.

### 3.3. Auditory central gain is enhanced during aging

ARHL is characterized by decreased peripheral input to the central auditory system resulting from cochlear degeneration (Liberman, 2017; Schmiedt et al., 1996; Xie, 2016), and alterations in central auditory processing (Atcherson et al., 2015; Xie et al., 2019; Xie et al., 2024). To investigate the age-related changes in the dynamics of auditory response across sound intensities, we examined ABRs in three age groups of CBA/CaJ mice. Representative recordings from young, middle-aged, and old mice are shown in Fig. 3A, demonstrating elevated hearing thresholds and an overall reduction in ABR wave amplitudes with age. On average, ABR threshold to clicks was 28 ± 4 dB peSPL in young mice (n = 70), elevated to 41 ± 9 dB peSPL in middle-aged mice (n = 31) and 55 ± 9 dB peSPL in old mice (n = 19) (Fig. 3B; Kruskal-Wallis test: P < 0.0001), with no significant sex differences observed in any age group. Remarkably, the amplitude of different ABR waves exhibited distinct age-related changes, with the greatest reduction observed in wave I amplitude and relatively smaller reductions in wave II and P_0_ amplitude (Fig. 3A). As demonstrated in Fig. 3C-D, ABRs from the same three mice exhibited a profound reduction in wave I amplitude in response to 90 dB peSPL clicks, whereas wave II and P_0_ amplitudes remained largely comparable across ages. Changes in wave peak amplitudes across all mice are summarized in Fig. 3E. Specifically, wave I amplitude retained its monotonic increase with click intensity but declined markedly with age (two-way repeated measures ANOVA; age effect: F_(2,117)_ = 161.4, P < 0.0001; intensity effect: F_(14, 1638)_ = 481.6, P < 0.0001; interaction: F_(28, 1638)_ = 129.6, P < 0.0001). Wave II amplitude also showed an overall reduction with age (two-way repeated measures ANOVA; age effect: F_(2,117)_ = 95.45, P < 0.0001; intensity effect: F_(14, 1638)_ = 253.0, P < 0.0001; interaction: F_(28, 1638)_ = 50.79, P < 0.0001). In addition, the dynamics of wave II amplitude across intensities changed from nonmonotonic in young mice to largely monotonic in middle-aged and old mice, with responses reaching a plateau at high intensities of 80-90 dB peSPL. Finally, wave P_0_ amplitude exhibited a relatively modest decline with aging (two-way repeated measures ANOVA; age effect: F_(2,117)_ = 28.14, P < 0.0001; intensity effect: F_(14, 1638)_ = 352.3, P < 0.0001; interaction: F_(28, 1638)_ = 13.30, P < 0.0001) and retained its monotonic increase with intensity.

**Figure 3.**
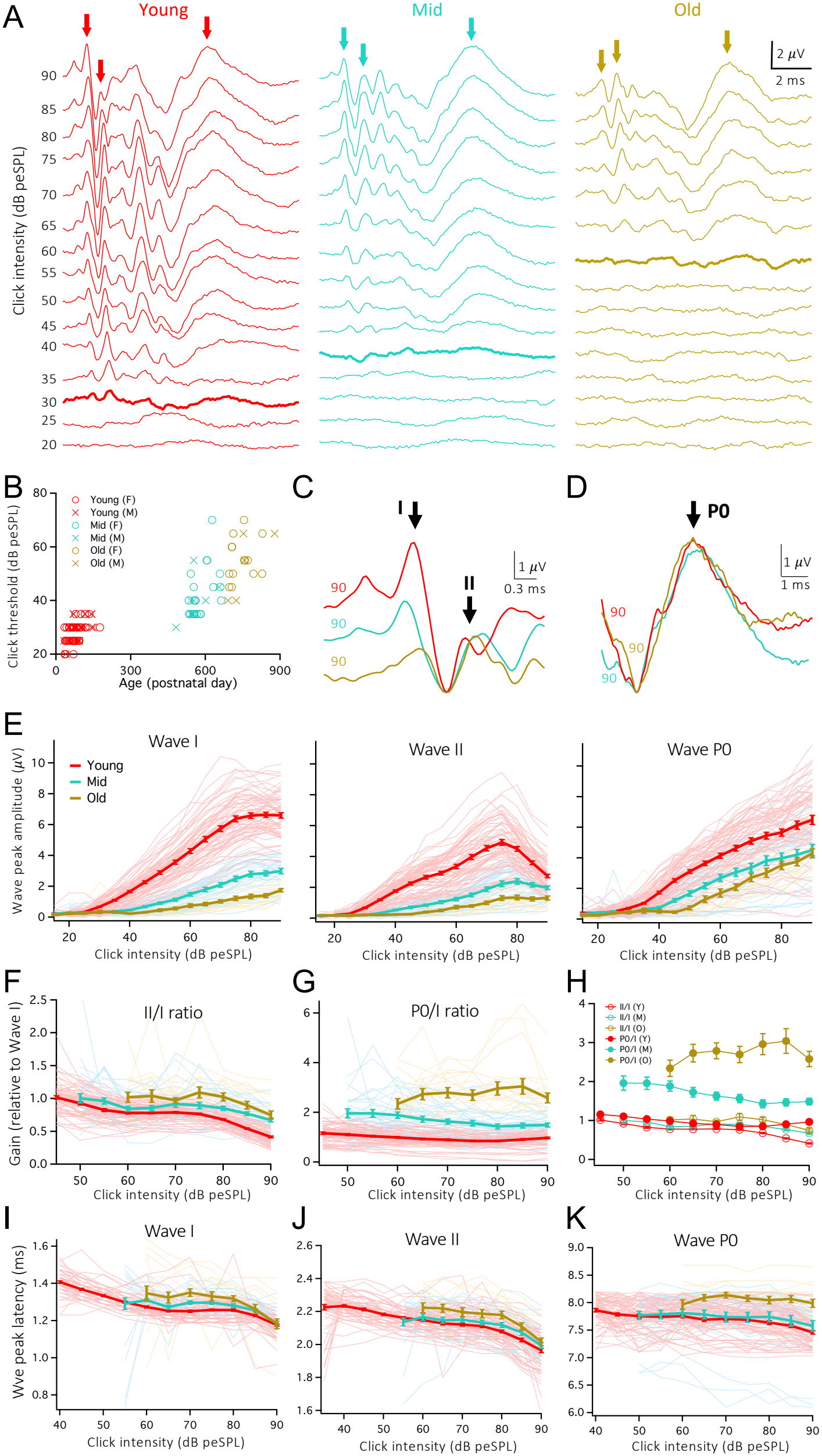
Auditory central gain is enhanced during aging. (**A**): Example ABRs to clicks from young, middle-aged, and old mice. Waves I, II, and P_0_ are marked by arrows. Thick traces mark hearing threshold. (**B**): Summary hearing threshold in all mice. (**C**): ABR traces from (**A**) to clicks at 90 dB peSPL, aligned at the trough after wave I. Notice that wave I amplitude decreased with age, but not wave II amplitude. (**D**): ABR traces from (**A**) to clicks at 90 dB peSPL, aligned at the trough preceding wave P_0_. Notice that wave P_0_ amplitudes were similar across ages. (**E**): Summary wave amplitudes in all three age groups of mice. (**F-G**): Summary gain at wave II (**F**) and wave P_0_ (**G**) in all mice. Notice that both gains were enhanced with age. (**H**) Summary plot of **(F**) and (**G**) to show that central gain enhancement became more robust during aging across all intensity levels. (**I-K**): Summary peak latencies of waves I (**I**), II (**J**), and P_0_ (**K**) during aging. Thin lines in **E-K** represent individual mice; thick lines represent mean ± SEM

We further characterized the age-dependent changes in central gain by calculating wave II/I and P_0_/I amplitude ratios. As shown in Fig. 3F-G, both ratios were significantly enhanced with age (two-way repeated measures ANOVA; II/I ratio: F_(2, 117)_ = 49.91, P < 0.0001; P_0_/I ratio: F_(2, 117)_ = 128.2, P < 0.0001), suggesting that auditory gains in both the CN and IC/AC were increased during aging to compensate for the reduced AN input. In particular, the enhancement in the P_0_/I ratio was markedly greater than that in the II/I ratio (Fig. 3H), suggesting that auditory central gain is more plastic in the IC/AC than that in the CN during aging and may therefore play a greater role in preserving robust auditory responses upon reduced peripheral input.

We next investigated the peak latency of wave I, II, and P_0_ across sound intensities and during aging. As shown in Fig. 3I-K, the peak latencies of all three waves significantly decreased with increasing sound intensity, a pattern observed in all age groups except for P_0_ in old mice (linear regression with negative slopes; young waves I, II, and P_0_: P < 0.0001; middle-aged wave I: P = 0.0389; middle-aged wave II: P = 0.0137; middle-aged wave P_0_: P = 0.0054; old wave I: P = 0.0199; old wave II: P = 0.0071; old wave P_0_: P = 0.8414). Across the three age groups, the peak latencies of all three waves were significantly prolonged with increasing age (two-way repeated measures ANOVA; wave I: F_(1,117)_ = 14.90, P < 0.0001; wave II: F_(2, 117)_ = 9.447, P = 0.0002; wave P_0_: F_(2, 117)_ = 11.89, P < 0.0001).

### 3.4. Central gain enhancement during aging was mainly driven by higher-order nuclei at equivalent sensation levels

The central gain enhancement during aging described above was assessed at actual sound intensities. However, hearing sensitivity differed among mice, as demonstrated by the variability in ABR thresholds within each age group and their significant elevation with age (Fig. 3B). We therefore investigated the dynamics of central gain based on hearing sensation levels (SLs), defined as sound intensities relative to ABR click threshold. Fig. 4A-C showed representative ABR waveforms from the same three mice in Fig. 3A at 30 dB SL, corresponding to actual sound intensities of 60, 70, and 90 dB peSPL, respectively. Across three age groups, the peak amplitudes of wave I and II significantly decreased with age (Fig. 4D; two-way repeated measures ANOVA; wave I: F_(2, 111)_ = 51.03, P < 0.0001; wave II: F_(2, 115)_ = 51.00, P < 0.0001), especially at high sensation levels. However, the peak amplitude of wave P_0_ remained largely comparable across three age groups at different sensation levels (two-way ANOVA; wave P_0_: F_(2, 115)_ = 0.2756, P = 0.7596), indicating that the magnitude of auditory response is preserved at high-order nuclei at the IC and AC, despite a significant reduction in peripheral input (Fig. 4D). The wave II/I ratio remained unchanged with age across different sensation levels (Fig. 4E; two-way ANOVA; age effect: F_(2, 820)_ = 0.9275, P = 0.3959), whereas the wave P_0_/I ratio was significantly enhanced with age (Fig. 4F; two-way ANOVA; age effect: F_(2, 850)_ = 421.9, P < 0.0001). Overall, these results suggest that, although the CN provides a substantial gain control of auditory responses across sound intensities, it does not contribute significantly to the enhancement of auditory response magnitude at equivalent sensation levels during aging, which instead is largely contributed by higher-order auditory nuclei (Fig. 4G).

**Figure 4.**
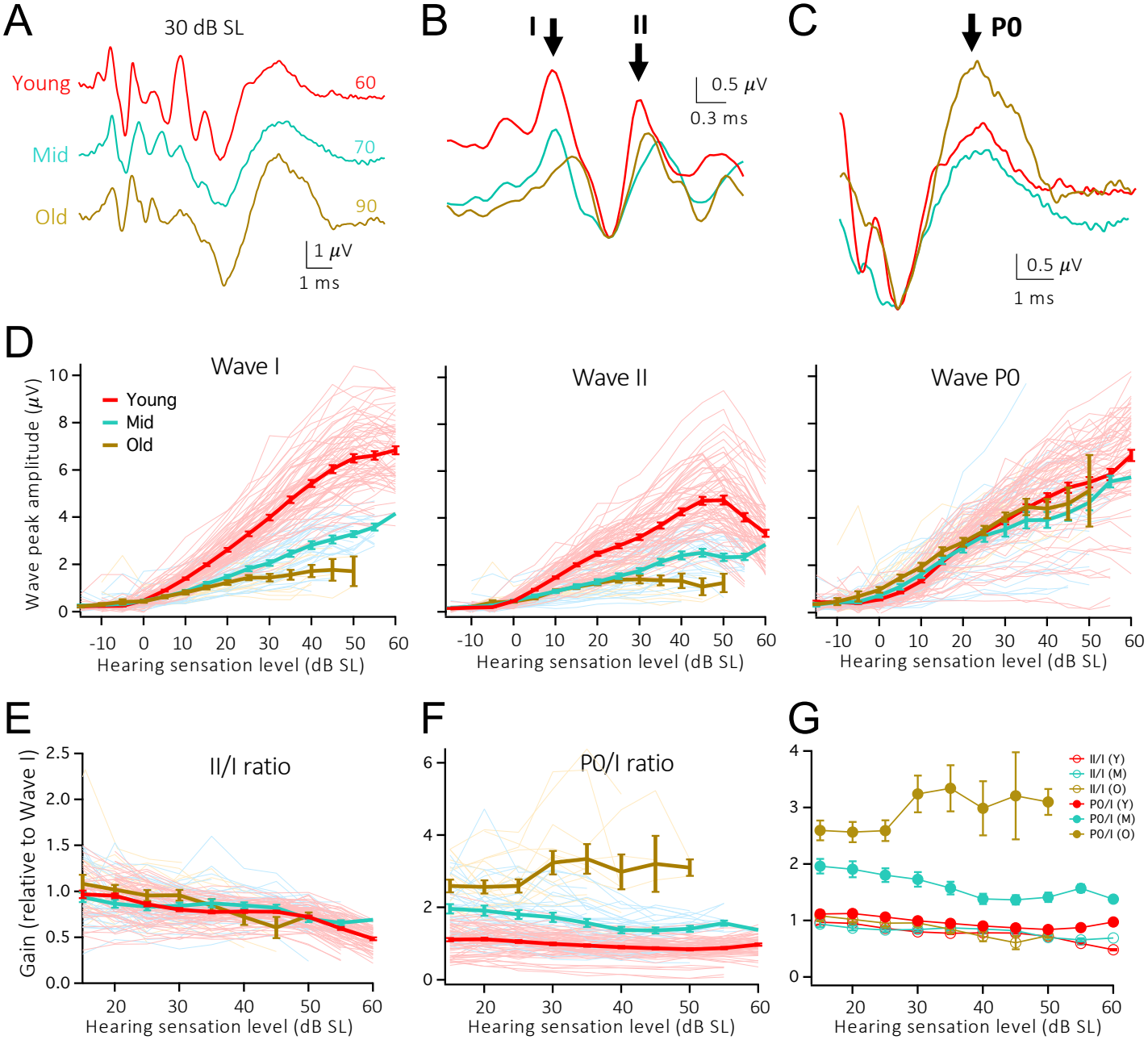
Central gains at sensation levels during aging. (**A**): ABRs to clicks at 30 dB SL from the same mice in Fig. 3A. Colored numbers mark actual click intensity in dB peSPL. (**B**): ABR waves I and II from (**A**) aligned at the trough after wave I. (**C**): ABR wave P_0_ from (**A**) aligned at the trough preceding wave P_0_. (**D**): Summary wave amplitudes in all three age groups to clicks at sensation levels. (**E-F**): Summary wave II/I ratio (**E**) and P_0_/I ratio (**F**) in all mice at sensation levels. (**G**) Summary plot of (**E**) and (**F**) to show that P_0_/I ratio was significantly increased with age across all sensation levels. Thin lines in **D-F** represent individual mice; thick lines represent mean ± SEM

### 3.5. Glycinergic inhibition reduces auditory central gain

One potential mechanism underlying the gain control of auditory response in the CN is neural inhibition, which is predominately mediated by glycine (Xie and Manis, 2014). CN principal bushy neurons, the main generator of ABR wave II (Melcher and Kiang, 1996), receive prominent glycinergic inhibition from CN interneurons including vertical cells of the dorsal CN and D-stellate neurons of the ventral CN (Campagnola and Manis, 2014; Wickesberg and Oertel, 1990; Xie and Manis, 2013; Zhang and Oertel, 1993), as well as efferent modulation by upper auditory nuclei (Schofield, 2012; Spangler et al., 1987). CN inhibitory neurons are innervated by the AN and subsequently suppress the activity of bushy neurons, thereby potentially regulating the auditory gain in the CN. To test this hypothesis, we treated 14 young CBA/CaJ mice with strychnine at the dose of 1.2 μg/g via IP injection to partially block glycinergic inhibition, and compared ABRs before and after treatment.

Strychnine treatment differentially altered ABR waveforms, as illustrated by the representative mouse shown in Fig. 5A. While ABR wave I was largely unchanged from those acquired under control, waves II and P_0_ showed increased amplitudes following strychnine injection (Fig. 5B-C). Across all 14 mice, wave I peak amplitude remained similar across sound intensities following strychnine treatment (Fig. 5D; two-way repeated measures ANOVA, strychnine effect: F_(1, 208)_ = 0.1912, P = 0.6624; intensity effect: F_(15, 208)_ = 211.3, P < 0.0001; interaction: F_(15, 208)_ = 0.5585, P = 0.9037). In contrast, peak amplitudes of wave II and P_0_ were significantly increased after strychnine, especially at high intensities (Fig. 5E-F, two-way repeated measures ANOVA; wave II: strychnine effect: F_(1, 208)_ = 30.99, P < 0.0001; intensity effect: F_(15, 208)_ = 152.4, P < 0.0001; interaction: F_(15, 208)_ = 0.9961, P = 0.4605; wave P_0_: strychnine effect: F_(1, 208)_ = 25.93, P < 0.0001; intensity effect: F_(15, 208)_ = 31.86, P < 0.0001; interaction: F_(15, 208)_ = 2.057, P = 0.0132). Consistently, the wave II/I and P_0_/I ratios were significantly increased following strychnine treatment (Fig. 5G-H, two-way repeated measures ANOVA; II/I ratio: strychnine effect: F_(1, 117)_ = 60.49, P < 0.0001; intensity effect: F_(8, 117)_ = 9.275, P < 0.0001; interaction: F_(8, 117)_ = 1.812, P = 0.0816; wave P_0_: strychnine effect: F_(1, 117)_ = 33.98, P < 0.0001; intensity effect: F_(8, 117)_ = 2.533, P = 0.0140; interaction: F_(8, 117)_ = 0.2583, P = 0.9778). These results suggest that glycinergic inhibition does not alter auditory responses in the AN, but significantly suppresses auditory activity in the CN and IC/AC, thereby contributing to reduced central gain in these nuclei.

**Figure 5.**
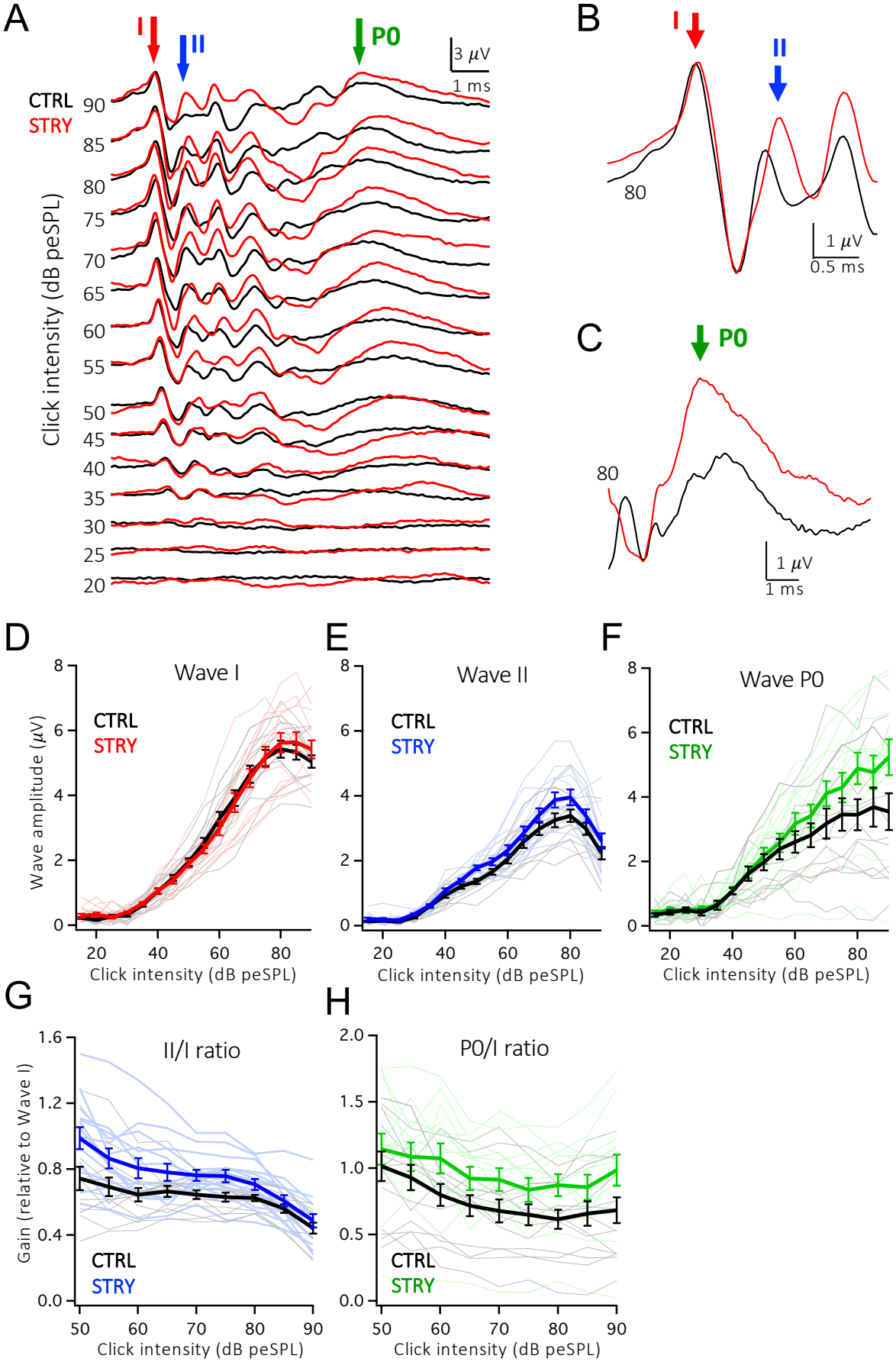
Glycinergic inhibition reduces auditory central gain in young mice. (**A**): Example ABRs to clicks from a young mouse under control (CTRL) and after strychnine injection (STRY). (**B**): Magnified view of ABR waves I and II to clicks at 80 dB peSPL from (**A**), aligned at the trough after wave I. (**C**): Magnified view of ABR wave P_0_ to clicks at 80 dB peSPL from (**A**), aligned at the trough preceding wave P_0_. Notice that waves II and P_0_ increased in amplitude after strychnine. (**D-F**): Summary peak amplitudes of waves I, II, and P_0_ in control and strychnine. (**G-H**): Summary gain at wave II (**G**) and wave P_0_ (**H**) in control and strychnine. Thin lines in **D-H** represent individual mice; thick lines represent mean ± SEM

### 3.6. Glycinergic inhibition remains functional in regulating central gain in middle-aged mice

We further investigated the contribution of glycinergic inhibition in auditory central gain during aging by performing the same strychnine treatment in 8 middle-aged mice. Similar to that in young mice, wave I peak amplitude was not significantly changed following strychnine treatment (Fig. 6A; two-way repeated measures ANOVA, strychnine effect: F_(1, 128)_ = 2.632, P = 0.1072; intensity effect: F_(15, 128)_ = 13.42, P < 0.0001; interaction: F_(15, 128)_ = 0.1215, P > 0.9999). In contrast, the peak amplitudes of wave II and P_0_ were significantly increased after strychnine (Fig. 6B-C, two-way repeated measures ANOVA; wave II: strychnine effect: F_(1, 112)_ = 20.01, P < 0.0001; intensity effect: F_(15, 112)_ = 11.25, P < 0.0001; interaction: F_(15, 112)_ = 0.3925, P = 0.9786; wave P_0_: strychnine effect: F_(1, 112)_ = 45.97, P < 0.0001; intensity effect: F_(15, 112)_ = 5.062, P < 0.0001; interaction: F_(15, 112)_ = 1.755, P = 0.0503). Both wave II/I and P_0_/I ratios were also significantly increased following strychnine treatment (Fig. 6D-E, two-way repeated measures ANOVA; II/I ratio: strychnine effect: F_(1, 56)_ = 6.784, P = 0.0118; intensity effect: F_(7, 56)_ = 0.2646, P = 0.9650; interaction: F_(7, 56)_ = 0.9593, P = 0.4696; wave P_0_: strychnine effect: F_(1, 56)_ = 29.41, P < 0.0001; intensity effect: F_(7, 56)_ = 0.5704, P = 0.7768; interaction: F_(7, 56)_ = 0.3809, P = 0.9097).

**Figure 6.**
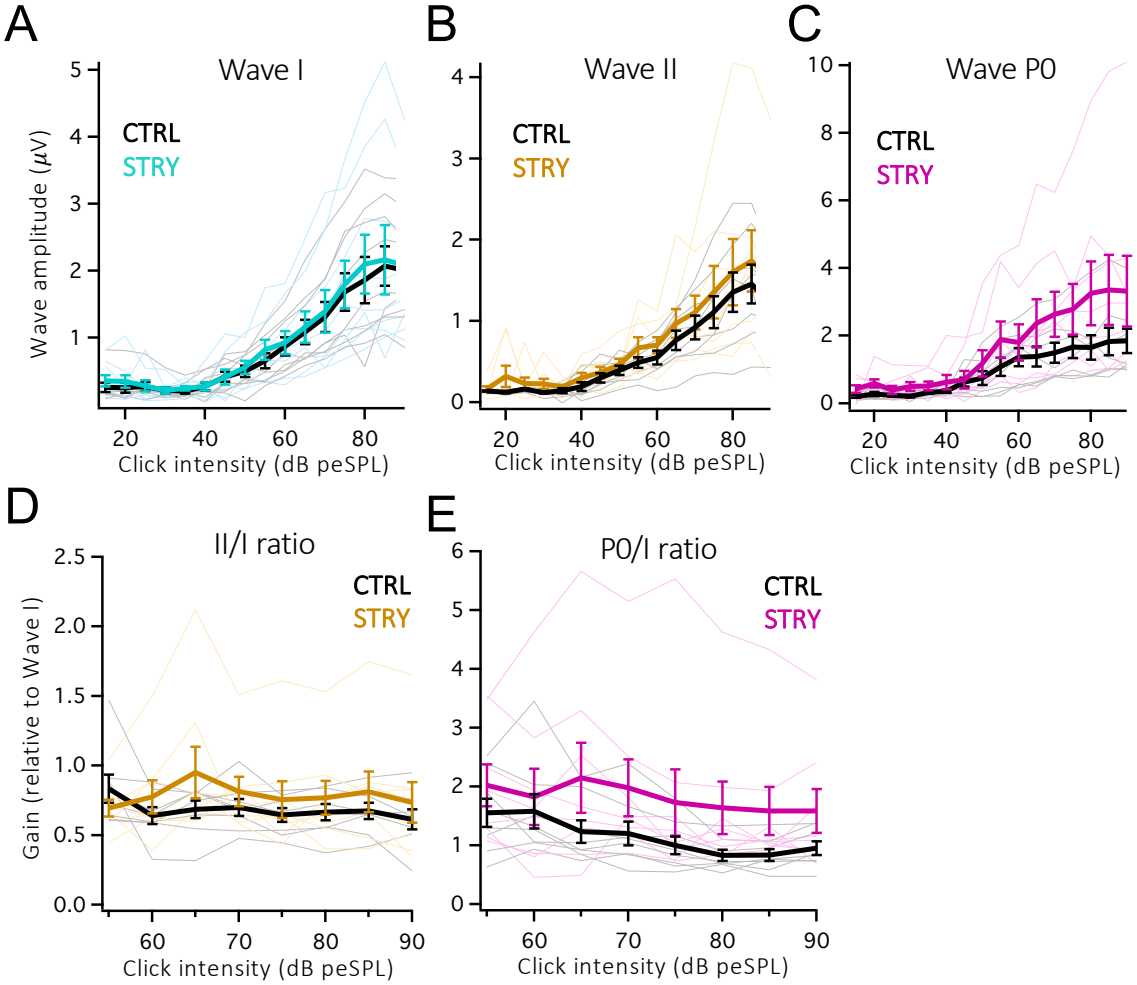
Glycinergic inhibition reduces auditory central gain in middle-aged mice. (**A-C**): Summary peak amplitudes of waves I, II, and P_0_ from middle-aged mice in control and strychnine. (**D-E**): Summary gain at wave II (**D**) and wave P_0_ (**E**) in control and strychnine. Thin lines represent individual mice; thick lines represent mean ± SEM.

We also attempted the same experiment in old mice but were not successful. These mice were more prone to mortality following strychnine injection, making it difficult to obtain reliable ABR recordings. Overall, the results indicate that, despite the notion that inhibition weakens with age, glycinergic inhibition remains functional in regulating auditory central gain at both the CN and IC/AC through middle age.

## 4. DISCUSSION

One of the main findings of this study was that ABR wave II amplitude increased non-monotonically with sound intensity and was robustly suppressed at high levels, suggesting that auditory activity in the CN is dynamically regulated across sound intensity. The suppression of wave II reached 60% at potentially harmful sound levels but was not observed in ABR wave I or P_0_, highlighting the significant role of the CN in regulating overall auditory activity and limiting potential excitotoxicity. Because the CN is the gateway to the central auditory system, this intensity-dependent regulation will influence auditory signals throughout the central auditory network. During aging, central gain in the CN increased, albeit less strongly than in the IC/AC, suggesting that the CN also contributes to counteracting reduced peripheral sensory input under pathological conditions, alongside the greater compensation observed in higher-order auditory nuclei (Auerbach and Gritton, 2022; Auerbach et al., 2014). Overall, we identify the CN as an important site of gain control in central auditory processing that not only dynamically regulates neural activity across sound intensities but also compensates for reduced sensory input under pathological conditions. Such gain control in the CN may be critical for maintaining appropriately scaled auditory activity throughout the central network to support auditory perception.

Despite the widespread use of ABR to assess hearing and auditory activity, we were surprised that the observed suppression of wave II amplitude at high sound intensities has received little attention in previous studies. Given its substantial variation in size and shape, ABR wave II was not analyzed in many studies using ABR. Among studies that examined wave II, most reported an increase or saturation of wave II amplitude with increasing stimulus intensity. However, a few studies did show suppression of ABR wave II amplitude at ≥ 90 dB SPL, including Stahl et al (2022) in macaque monkeys and Saber et al (2024) in mice, as well as Tait et al (1987) that reported a negative correlation of wave II amplitude and sound intensity in both rats and humans. These discrepancies across studies may arise from differences in species, stimulus parameters, recording conditions, physiological state, and approaches in wave-identification and amplitude measurement. In this study, we clearly identify wave II in all mice and demonstrate its robust suppression at intensities above 75 dB peSPL, revealing the dynamic regulation of auditory activity in the CN across sound levels.

The observed central gain control of auditory activity in the CN extends the well-established gain control processes in the cochlea, including the amplification of weak sounds by outer hair cells, efferent suppression at high sound intensities (Avan et al., 2013; Guinan, 2006; Robles and Ruggero, 2001; Yates et al., 1990), and differential processing of sound signals across intensities by inner hair cells and subtypes of type I spiral ganglion neurons (SGN) with distinct dynamic ranges (Liberman, 1978; Moser et al., 2023; Taberner and Liberman, 2005). In particular, CN principal bushy neurons, the main generator of ABR wave II (Melcher and Kiang, 1996), receive converging inputs from different subtypes of types I SGNs (Wang et al., 2021). Depending on the composition of these SGN subtypes, individual bushy neurons can encode sound signals with distinct thresholds and dynamic ranges (Blackburn and Sachs, 1989; Joris et al., 1994a; Joris et al., 1994b; May and Sachs, 1992; Rhode and Smith, 1986), collectively spanning the full range of sound intensities. Meanwhile, bushy neurons also receive strong glycinergic inhibitory input from CN interneurons (Campagnola and Manis, 2014; Wickesberg and Oertel, 1990; Wu and Oertel, 1986; Xie and Manis, 2013), notably D-stellate neurons (Palmer et al., 2003), which are predominantly innervated by low- and medium-spontaneous rate SGNs (Xie et al., 2024) and thus provide inhibitory input to suppress bushy neuron activity at medium and high intensities. Indeed, strychnine injection in mice did not alter ABR wave I (Fig. 5D) but significantly increased wave II amplitude at high intensities (Fig. 5E), suggesting that glycinergic inhibition contributes to central gain regulation of auditory activity in the CN (Fig. 5G). Strychnine injection similarly affected wave P_0_ (Fig. 5F) and P_0_/I ratio (Fig. 5H), which may reflect the combined effect of enhanced CN gain and disinhibition of the IC/AC network. It is worth noting that strychnine treatment did not completely eliminate the suppression of wave II amplitude at high intensities, which may indicate an insufficient strychnine dose or limited penetration of strychnine into the brain. We attempted to try higher doses of strychnine, which resulted in a high mortality, making the experiment not feasible.

Under pathological conditions, including noise-induced injury and aging, cochlear damage and degeneration reduce peripheral sensory input to the central auditory system, as reflected by a decreased ABR wave I amplitude (Kujawa and Liberman, 2009, 2015). Subsequently, neural activity in the central auditory system rapidly adapts through enhanced central gain to compensate for reduced sensory input, with these compensatory changes occurring predominantly in higher-order auditory nuclei such as the IC and AC (Auerbach et al., 2014; Chambers et al., 2016a; Chambers et al., 2016b; Harris et al., 2022; Salvi et al., 2016). Our findings in aged CBA/CaJ mice are consistent with these previous reports, demonstrating robust enhancement of central gain in the IC/AC during aging. We also found that the central gain at the CN enhanced with age, but to a much lesser extent than in the IC and AC (Fig. 3F-H), and remained unchanged at sensation levels (Fig. 4E). These findings suggest that, although the CN neural network plays a powerful role in regulating auditory activity across sound intensity under normal hearing, it remains tightly coupled to AN input and has only a limited capacity to compensate for reduced sensory input under pathological conditions. In this case, reduced AN input to principal bushy neurons during aging (Xie and Manis, 2017) is accompanied by a parallel reduction in auditory drive to D-stellate inhibitory neurons (Wang et al., 2019), which may form the basis of a more rigid neural network in the CN and limit its capacity for central compensation. In contrast, neural circuits in higher-order nuclei are likely more complex and exhibit enhanced plasticity, potentially supporting a greater capacity for central compensation.

This study had several limitations. First, ABRs were recorded only in response to clicks, rather than tone bursts at different frequencies. In our experimental setup, tone-evoked ABR waves had smaller amplitudes and less distinct wave peaks than click-evoked ABRs, making their reliable identification and measurement more challenging. Nevertheless, we do not expect our findings would differ substantially with different stimulus types. Second, for similar reasons as described above, ABR waves III, IV, and V were not included in the analysis. As shown in Fig. 3A, these ABR waves exhibited less distinct peaks, particularly at high stimulus intensities and in middle-aged and old mice. These ABR components appeared to be suppressed at high sound intensities (> 80 dB peSPL), but this apparent suppression could also be attributable to substantial temporal overlap between adjacent waves and/or reduced neural input from the CN, assuming that decreased wave II amplitude at high sound intensities reflects reduced CN output strength. Overall, it is possible that auditory brainstem nuclei beyond the CN exert additional gain control of auditory responses across stimulus intensities and help compensate for weakened sensory input during aging, thereby contributing to the increased P_0_/I ratio (Fig. 3H). Finally, the use of ABR wave amplitudes and II/I and P_0_/I amplitude ratios may not fully capture overall auditory activity or accurately index central gain within the auditory nuclei. ABR waves primarily reflect synchronized neuronal firing that may not encompass the full extent of auditory activity within the central network, which involves diverse neuronal cell types operating across different time scales and with distinct temporal dynamics. Detailed investigation of large populations of individual auditory neurons are warranted to further elucidate the central regulation of auditory activity across different nuclei under both normal hearing and pathological conditions.

In summary, our findings showed that the CN is an important site of gain control in the regulation of overall central auditory activity. As the first nucleus and gateway of the central auditory system, the CN is uniquely positioned to dynamically regulate auditory activity and help maintain appropriately scaled responses along the ascending auditory pathway, thereby supporting hearing across a wide dynamic range and under different hearing conditions.

## CRediT authorship contribution statement

**Shengyin Lin**: Investigation, Data curation, Writing – review & editing. **Guanyu Li**: Investigation, Data curation, Writing – review & editing. **Nicholas Andresen**: Writing – review & editing. **Hua Zhu**: Writing – review & editing. **Shuman He**: Writing – review & editing. **Ruili Xie**: Conceptualization, Methodology, Investigation, Data curation, Formal analysis, Supervision, Writing – original draft, Writing – review and editing, Funding acquisition.

## Acknowledgements

This work was supported by NIH grants R01DC020582 and P01AG051443.

